# Enabling AI-Driven Scientific Reasoning Through Connected Experimental Data

**DOI:** 10.64898/2026.12.16.772987

**Authors:** Sita Sirisha Madugula, Spenser R. Brown, Lance X. Zhang, Amber N. Bible, Ruben Millan-Solsona, Marti Checa, Liam Collins, Lynnicia N. Massenburg, Alexis N. Williams, Chanda R. Harris, Asraful Haque, Sumner B. Harris, Eric Hoglund, Jack Lasseter, Scott T. Retterer, Jennifer L. Morrell-Falvey, Rama K. Vasudevan

**Affiliations:** Center for Nanophase Materials Sciences, Oak Ridge National Laboratory, Oak Ridge, Tennessee, USA; Biosciences Division, Oak Ridge National Laboratory, Oak Ridge, Tennessee, USA

## Abstract

Scientific discovery increasingly depends on connecting experimental measurements to enable integrated analysis, scientific reasoning, and subsequent investigations. However, despite the growing volume and diversity of facility-generated data, fragmentation across acquisition systems, metadata records, and analysis workflows limit their collective use. Here, we introduce a facility-level framework that transforms disconnected experimental measurements into a traceable, computationally accessible resource for artificial intelligence (AI)-assisted scientific analysis. The framework integrates QR-based sample tracking, automated workflow orchestration, and literature-grounded agentic AI. An in-house QR tracking system preserves physical sample identity, while Apache Airflow, hosted on a cloud-based virtual machine, automatically orchestrates data transfer, standardization, DataFed registration, and downstream machine-learning (ML) analysis as new data become available. Model Context Protocol (MCP) tools provide a locally hosted Gemma:12b large language model (LLM) agent with access to experimental records and executable analysis functions, while retrieval-augmented generation (RAG) supplies supporting scientific literature. This infrastructure enables the agent to retrieve continuously acquired experimental data, select and execute appropriate quantitative analyses, and answer dataset-specific scientific questions based on the resulting evidence. In a demonstration involving interrogation of atomic force microscopy (AFM) and cryogenic electron microscopy (cryo-EM) heterogenous datasets, the agent recognized the incompatibility of raw measurements arising from different imaging principles and proposed morphological descriptors as candidates for subsequent cross-modal analysis. This demonstrated the agent’s ability to identify a scientifically plausible analysis strategy without performing multimodal fusion. Literature grounding was evaluated through LLM-based, human, and independent external-model assessments. In a 50-question retrieval benchmark, relevant evidence appeared among the top three retrieved passages for 84% of questions. A paired ablation comparing the same LLM with and without RAG showed improvements in answer correctness, completeness, and overall quality, with fewer unsupported claims. Independent human evaluation corroborated these improvements, while a claim-level audit using GPT-5.6 Sol found that 97.2% of generated factual claims were supported by retrieved evidence. Together, this work establishes a facility-level methodology that connects heterogeneous experimental data, automated quantitative analysis, and literature-grounded AI reasoning to support subsequent scientific investigations.

## 1. Introduction

Advances in automated microscopy, machine learning, and high-throughput characterization have accelerated the generation of large, heterogeneous experimental datasets, increasing the need for infrastructure that supports systematic metadata capture, provenance tracking, and data reuse. However, the infrastructure required to manage and connect these datasets has not always evolved at the same pace^1,2^. In many laboratory and user-facility settings, the path from a physical sample to a scientific conclusion still depends on several sequences of manual operations. Samples are identified using local naming conventions, files remain on instrument computers until transferred, analysis is initiated separately, and metadata and derived results may be stored in different locations^3,4^. These practices are workable at individual dataset scale but become increasingly difficult to maintain as the number of samples, instruments, users, and analysis workflows grows. This fragmentation limits the collective use of experimental data for quantitative analysis, cross-experiment comparison, and subsequent scientific investigation. The challenge is therefore not only how to acquire or analyze experimental data, but how to transform continuously accumulating measurements into a connected and computationally actionable scientific resource.

The same fragmentation also presents a problem for scientific artificial intelligence (AI). A language model may generate scientifically plausible interpretations of AFM or cryo-EM measurements without directly accessing or analyzing the underlying experimental data^5,6^. However, a plausible answer is not necessarily an experimentally grounded answer. For an AI assistant to participate meaningfully in scientific workflows, it must know which sample and dataset are being discussed, access and inspect the relevant measurements and associated metadata, determine and execute appropriate analyses, and distinguish direct observations from interpretations. When an explanation depends on knowledge outside the experimental record, the supporting literature should also be accessible and traceable. Retrieval-augmented generation (RAG) provides language models with access to external evidence^7^, while recent tool-enabled scientific agents extend LLMs with databases and executable computational functions^8,9^. However, these capabilities commonly address individual stages of the scientific workflow. Reasoning over continuously accumulating facility data requires an infrastructure in which physical samples, their digital records, heterogeneous measurements, metadata, and derived analyses remain connected and computationally accessible.

Here we report on a framework that addresses these requirements as a connected data lifecycle rather than as a collection of independent software components. The workflow connects QR-based sample identification and experimental data acquisition with automated processing, analysis, and AI-assisted scientific interrogation. Apache Airflow^10^ provides the orchestration layer, while DataFed^11^, a federated scientific data management system, enables the organization, retrieval, and provenance tracking of experimental data and associated metadata. Model Context Protocol (MCP)^12,13^ tools expose DataFed and scientific-analysis functions to a locally hosted language model, and a RAG service provides literature evidence for scientific interpretation. Previously, we reported a facility-level pipeline for scientific data management and computation^14^. Here, we extend the infrastructure through QR-based sample tracking, automated workflow orchestration, and literature-grounded agentic AI, enabling collective interrogation of experimental datasets, execution of quantitative analyses, and identification of directions for subsequent scientific investigations.

The purpose of this architecture is to ensure that facility measurements remain connected, tracked, and continuously available for downstream computational analysis and scientific interpretation. This enables accumulated facility measurements to be interrogated collectively rather than as isolated experiments. Maintaining the relationships among samples, measurements, metadata, provenance, analysis tools, and literature allows an agent to retrieve related experiments, determine which measurements are scientifically comparable, perform quantitative analyses, and identify when heterogeneous data require alternative representations rather than direct comparison (Figure 1). We investigate whether this connected experimental context can support progression from analysis of individual datasets toward cross-experiment and cross-modality reasoning that identifies scientifically appropriate strategies for subsequent investigation.

**Figure 1.**
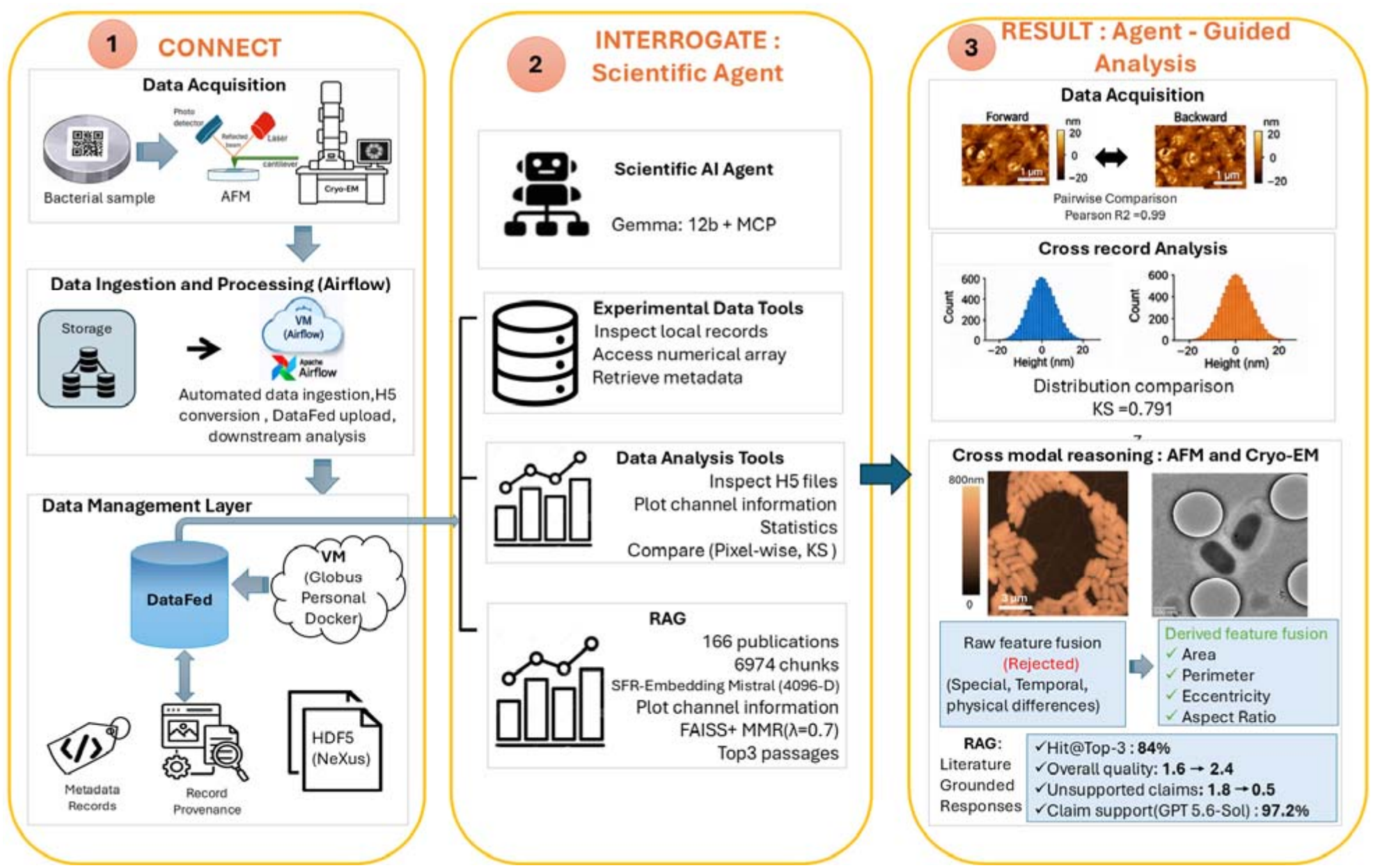
Facility-scale agentic AI framework connecting experimental data, ML analysis pipelines, and literature grounding. QR-based sample tracking and automated workflows ensure that experimental measurements remain traceable and computationally accessible. Model Context Protocol (MCP) tools and retrieval-augmented generation (RAG) provide the AI agent with access to experimental records, executable analytical functions, and scientific literature, enabling collective data interrogation, quantitative analysis, and scientific reasoning to guide subsequent experimental investigations.

## 2. Materials and Methods

### 2.1 Sample tracking architecture

An in-house graphical user interface (GUI) is developed for sample registration and QR-code generation, with a label printer and QR-code scanner connected to the instrument workstation. Before acquisition, experimentalists register sample information and attach the generated QR label to the sample or its carrier. At the microscope, scanning the label retrieves the associated DataFed collection identifier and sample information, linking subsequent measurements to the registered sample across instruments or experimental sessions. The GUI also supports individual and batch file uploads, HDF5 standardization, and provenance tracking. This setup integrates sample tracking into existing acquisition procedures without modifying microscope hardware or software, while automated data transfer, processing, and DataFed registration are handled by the workflows described in Sections 2.2-2.4.

### 2.2 Instrument-to-workflow data transfer

All experimental instruments operate within a network-restricted facility environment. To establish centralized data access, facility-managed network storage is used to transfer acquisition files to the Center for Nanophase Material Sciences (CNMS) computing infrastructure without modifying instrument acquisition systems. Shared drives are mounted onto CNMS virtual machine (VM) using the Network File System (NFS) protocol enabling access to newly acquired files. Two ingestion pathways into DataFed are implemented in this workflow. a) manual upload of individual or batch files through the GUI and b) automated ingestion from designated directories on the instrument computers to staging directory within VM via mounted shares. Once established, Apache Airflow deployed on the VM coordinates persistent data monitoring, data upload (into DataFed) and workflow execution independent of instrument acquisition, eliminating the need to manually initiate data transfer and processing after each experiment. The orchestration of file staging, standardization, DataFed registration, and downstream analysis is described in Section 2.3.

### 2.3. Apache Airflow setup as data orchestrator

Apache Airflow (v2.10.5) is deployed as a persistent system service on the CNMS MicroFlows virtual machine to orchestrate data staging, HDF5 standardization, DataFed registration, image analysis, and visualization. The implementation consists of four independently managed directed acyclic graphs (DAGs), each executing a defined processing stage through Python-based tasks. Workflow schedules, execution status, and task logs are managed through the Airflow scheduler and web interface. The Airflow workflows were configured for periodic execution, with the data-staging, segmentation, and visualization DAGs scheduled at approximately 5-, 7-, and 8-minute intervals, respectively. Each DAG operates independently, allowing recurring execution of its designated processing tasks. In addition to their scheduled execution, Airflow also allows individual DAGs to be triggered manually on demand.

#### 2.3.1. Data staging

The staging DAG monitors a designated acquisition directory on the facility’s shared drive, to which the AFM instrument directly saves acquired data. This shared storage is mounted on the MicroFlows VM, allowing newly acquired files to be automatically copied to the VM’s staging directory for downstream processing. The source-directory and the destination DataFed collection are specified through a json configuration file, enabling ingestion workflow to be switched between accessible instrument storage locations without modifying the underlying DAG code. Here, the staging workflow is configured to monitor two mounted drives associated with pulsed laser deposition (PLD) for BaTiO_3_ thin-film growth and AFM for subsequent characterization of thin-film morphology and functional properties, respectively. The workflow is scheduled at five-minute intervals and identifies newly acquired or modified files for staging. A file-stability threshold excludes recently modified files from transfer. Once configured, eligible files are copied into the staging directory, with previously synchronized files excluded from repeated processing.

#### 2.3.2. Data standardization and registration

The second DAG processes the staged microscopy files using the three core data infrastructure packages developed in house, namely SciFiReaders^15^, sidpy^16^, and pyNSID^17^. For the microscopy datasets, six acquisition formats are supported: .gwy, .ibw, .mrc, .spm, .nid, and .czi, allowing a wide range of scientific instrument from different commercial vendors to be integrated. The workflow extracts available instrument headers, measurement channels, spatial information, and acquisition metadata, and converts the data into HDF5 files organized according to the NeXus structure^18^. Instrument-derived and user-supplied metadata are incorporated into the standardized records and both raw and standardized files are uploaded into DataFed collection, with their provenance relationships maintained.

#### 2.3.3. Model deployment and quantitative analysis

The third DAG, primarily for segmentation, executes a Python-based image-analysis pipeline on designated HDF5 datasets. For the AFM bacterial-image application, a pretrained YOLO segmentation model is used to generate object masks and overlays, followed by morphological feature extraction using image-region measurements^19^. Image-derived measurements are converted to physical units using spatial calibration information obtained from the metadata in the HDF5 dataset. The analysis script, model weights, input directory, and output locations are maintained separately from the ingestion and registration workflows. Segmentation is restricted to datasets compatible with the trained model. The workflow is designed flexibly to accommodate any dataset-specific model.

#### 2.3.4. Result Visualization

The fourth DAG namely manages the execution of a Dash-based visualization application. The application reads previously generated image overlays and measurement tables from the configured output directories and provides interactive visualization of the analysis products. The Dash application operates independently of model inference and reads the stored outputs without re-executing the segmentation pipeline.

### 2.4 DataFed setup

DataFed provides data, metadata, and provenance management layer connecting automated experimental workflows with the scientific agent. In DataFed, a data record is an individual dataset and its associated metadata that is assigned to a unique identifier (record ID). Related data records are organized into collections, each identified by a unique collection ID. Collections enable the grouping of measurements associated with a sample, experiment, or research project. Provenance is maintained through explicit relationships between data records, linking original measurements to standardized datasets and derived analysis products. Data transfer into DataFed is supported through Globus endpoints^20^ configured on instrument computers for GUI-initiated uploads and on cloud VM for centralized automated ingestion via Airflow. On the VM, Globus Connect Personal runs in a Docker container with a staging directory accessible to the Airflow DAGs. This arrangement enables files from instrument-side storage to be staged, standardized, and transferred to DataFed automatically, while the GUI supports initial instrument-side data registration.

### 2.5. Scientific agent and MCP tools

#### 2.5.1 MCP server-client architecture

A scientific AI agent is developed by integrating a locally hosted Gemma:12b^21^ LLM with the MCP to enable natural-language interaction with experimental datasets and computational analysis functions. The architecture comprises an MCP server, an MCP client, and backend services for experimental data retrieval and analysis. The MCP server is implemented using FastMCP from the official MCP Python SDK^22^ framework. Each tool exposes its name, description, and input parameters to the client enabling standardized communication between the LLM and the underlying scientific software.

#### 2.5.2 DataFed access tools

In DataFed, experimental datasets are represented as uniquely identifiable data records containing references to scientific files and associated metadata. Related records are organized into collections, while provenance relationships connect original measurements to their standardized and derived datasets, preserving their experimental and computational history. To make this information accessible to the scientific agent, the MCP server interfaces with DataFed through a custom Python class (DataFedTool). Six tools are registered to support these operations allowing the agent to access experimental records, detailed metadata, measurements and relationships between original and derived datasets based on their DataFed IDs. These tools use DataFed collection and record IDs to access experimental information independently of the original acquisition directory structure living on the staging directory within the VM. To support accessing scientific files, a record-resolution function is implemented to locate the corresponding dataset using its DataFed identifier. Files available through the local staging environment are accessed directly, while files unavailable locally can be retrieved temporarily from DataFed. Temporarily retrieved files are removed after processing, whereas existing source files are preserved. The registered functions and their input–output specifications are summarized in Supplementary Table 1.

#### 2.5.3 MCP client and analysis tools

Scientific analysis functions are implemented in a separate Python ScientificTool class that use h5py^23^, NumPy^24^, SciPy^25^, and Matplotlib^26^. Five MCP tools support HDF5/NeXus dataset inspection, visualization of one- to three-dimensional arrays, and quantitative analysis. These tools generate histograms, descriptive statistics, and comparative measurements, including pixel-wise differences, root-mean-square error, Pearson correlation, and Kolmogorov-Smirnov statistics. Both spatial and distribution-based comparisons are supported, with the latter not requiring pixel-level correspondence. These functions operate on numerical arrays retrieved from the underlying scientific files, with calculated statistics and generated visualization paths returned through the MCP interface. These functions are also summarized in Table S1 and the mathematical computations used in scientific-analysis functions are given in Table S2 of Supporting Information

#### 2.5.4 LLM integration

The locally hosted Gemma:12b model is integrated with MCP-enabled tools to provide access to experimental data, quantitative analysis functions, and scientific literature. In response to natural-language queries, the agent selects and executes appropriate tools, with complex analytical tasks handled through successive tool calls. Literature grounding is provided through a retrieval-augmented generation (RAG) service hosted within the CNMS cloud (Section 2.6). Importantly, numerical calculations are performed by executable analytical functions directly on experimental datasets rather than by the LLM. This architecture enables the agent to combine experimental evidence, quantitative results, and scientific literature for data-driven scientific reasoning. Technical implementation details are provided in the Supporting Information.

### 2.6 Retrieval-Augmented Generation (RAG) architecture

To enable literature-grounded scientific reasoning, a curated corpus of 166 publications and 6,974 text chunks covering topics involving microscopy, biofilms, multimodal imaging, and quantitative analysis was assembled. The retrieval framework combines SFR-Embedding-Mistral^27^ embeddings, FAISS^28^ indexing, and maximal marginal relevance (MMR)^29^ to balance semantic relevance and diversity. The three highest-ranked passages are supplied to the scientific agent as supporting evidence for scientific interpretation. Detailed corpus preparation and retrieval configurations are provided in the Supporting Information.

### 2.7 Evaluation of RAG retrieval and grounding abilities

The RAG framework was evaluated using 50 scientific questions derived from 50 distinct publications to assess literature retrieval performance and its influence on response quality. Retrieval performance was assessed through source recovery and semantic relevance of the retrieved passages. A blinded, paired ablation study comparing Gemma-only and RAG + Gemma responses evaluated the contribution of literature grounding to response correctness, completeness, overall quality, and unsupported claims. To assess potential model-specific evaluation bias, an independent human evaluation was conducted on a randomly selected 10-question subset, while an external model (OpenAI GPT-5.6 Sol)^32^ performed a claim-level grounding audit of all 50 RAG-supported responses. Detailed evaluation procedures and metric definitions are provided in the Supporting Information.

## 3. Results and Discussion

### 3.1. Airflow-orchestrated experimental data processing and agent-accessible registration

Apache Airflow established an automated path from newly acquired experimental data to standardized, provenance-linked records accessible to downstream analysis and the scientific agent. Four workflows coordinated data staging, HDF5/NeXus standardization, DataFed registration, dataset-specific image analysis, and visualization (Fig. 1). The workflow is demonstrated using *Pantoea YR343* bacterial datasets from AFM and in situ reflection high-energy electron diffraction (RHEED) datasets acquired from barium titanate/strontium titanate (BTO/STO) thin-film sample during PLD experiment, demonstrating data ingestion from distinct experimental sources. Newly detected files are transferred from facility-accessible storage to staging and processed through the DataFed orchestration workflow, preserving the original measurements while generating standardized, machine-accessible representations. Standardized records could subsequently initiate dataset-specific analysis. For compatible *Pantoea YR343* AFM datasets, the workflow triggered a pretrained YOLO segmentation model^19^ that generated masks, image overlays, and quantitative morphological descriptors in physical units. Because the model was trained specifically on *Pantoea YR343* bacterial images, segmentation is restricted to compatible datasets. Other datasets proceeded through ingestion, standardization, and DataFed registration without invoking the model. Together, the Airflow workflows (Figure 2) automated progression of newly acquired files to standardized, provenance-tracked records ready for dataset-specific analysis which are subsequently accessible to the MCP-enabled scientific agent.

**Figure 2:**
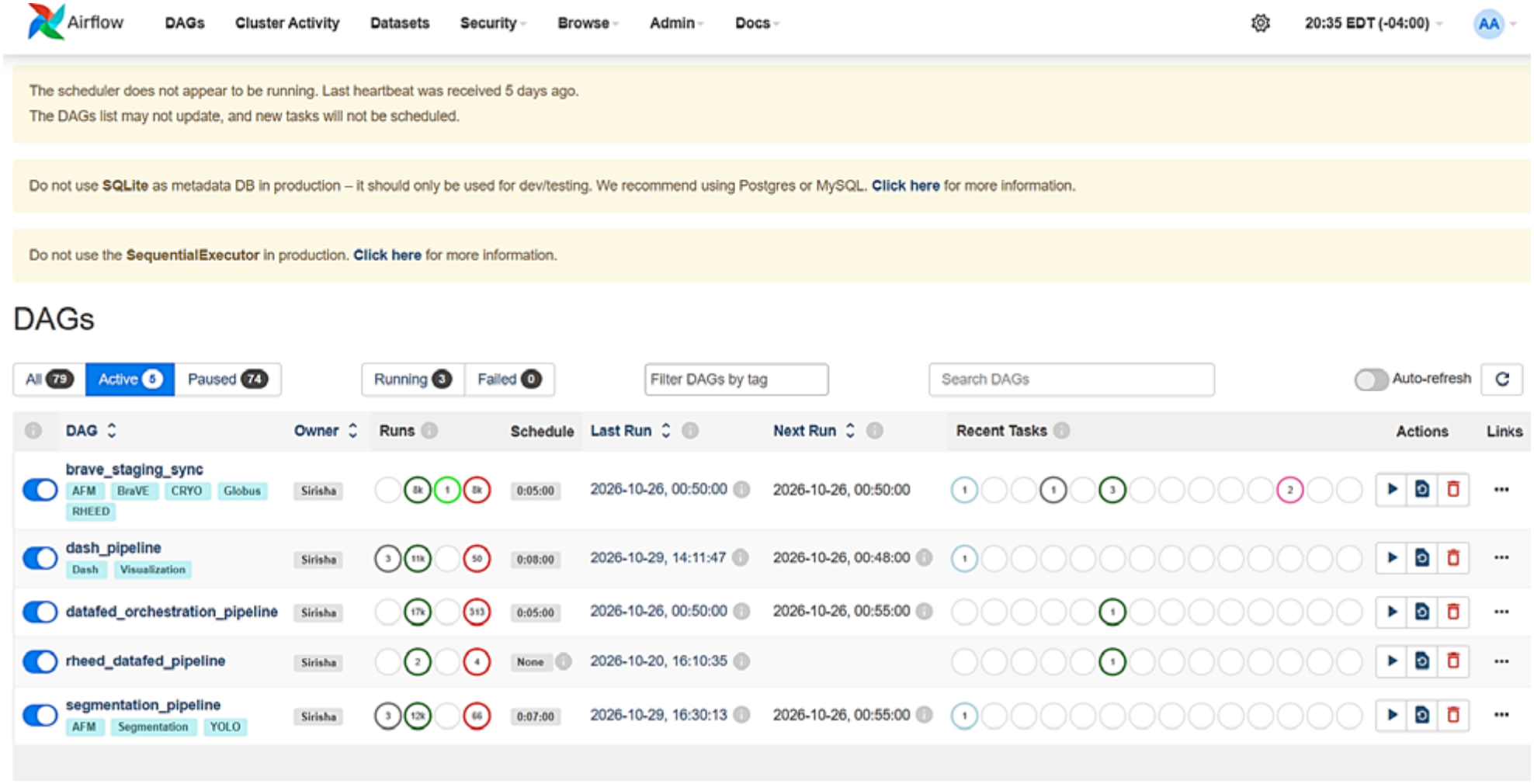
Airflow user interface depicting the four DAGs described in the study.

### 3.2. GUI-based cross-modality sample tracking and experimental provenance

QR-based identification enabled physical specimens to retain a persistent digital identity across characterization instruments (Fig. 3). This was demonstrated with *Pantoea YR343* samples characterized by confocal microscopy, AFM, and cryo-EM. Following initial registration, the generated QR code is retained on the physical sample case and scanned during subsequent experiments, allowing modality-specific records to remain associated with the same originating sample. The same approach also allows linking longitudinal organization of datasets acquired at different bacterial growth time points (0.5, 1, and 2 h intervals) shown in Figure S3. The resulting organization therefore preserved experimental lineage across both characterization modality and acquisition time rather than treating each measurement as an unrelated file.

**Figure 3.**
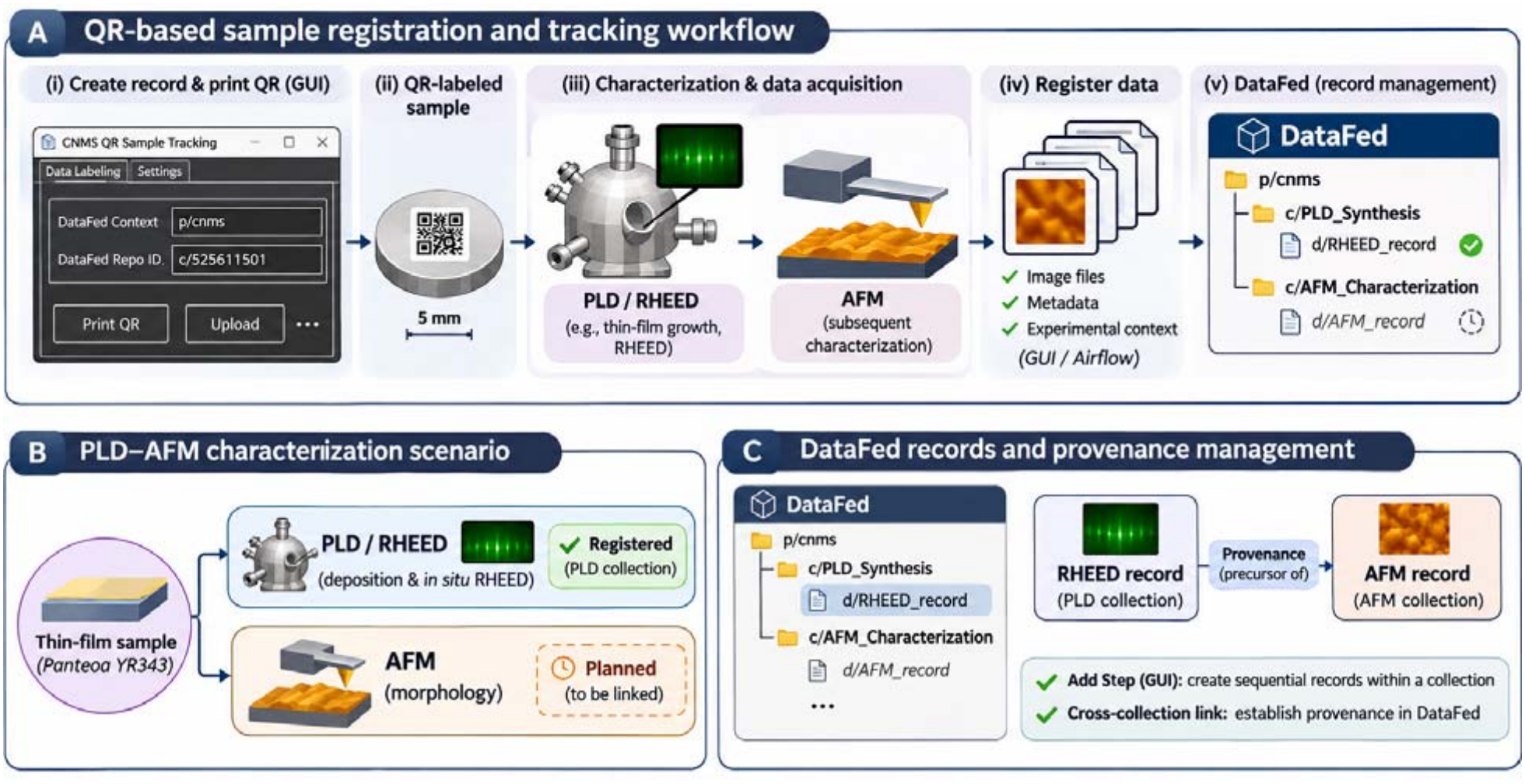
QR-based sample tracking and experimental provenance across characterization instruments. (A) GUI-based sample registration, QR-label generation, and existing sample identifier retrieval during subsequent characterization, followed by experimental data registration through the GUI or automated Airflow workflows. (B) PLD-AFM characterization scenario showing RHEED data acquisition and registration, with subsequent AFM characterization to be associated with the same specimen. (C) DataFed record organization and provenance between records, illustrating the representation of precursor relationships and the manual establishment of links between records in different collections.

The same tracking strategy was extended to a BaTiO₃ thin film monitored by in situ RHEED during PLD and subsequently characterized by AFM (Figure 3B). The QR identifier linked measurements acquired during film growth with subsequent AFM measurements of the same film. The QR identifier linked RHEED measurements acquired on a sample grown in PLD chamber with subsequent AFM measurements of the same sample. RHEED files written to facility storage are staged through MicroFlow and registered in DataFed. Thus, the QR identifier preserved relationships between the physical specimen and measurements across instruments, while DataFed provenance linked original measurements, standardized datasets, and derived analysis products (Fig. 3C), establishing a traceable experimental history from sample to downstream data products.

### 3.3 Increasing autonomy in agent-driven analysis of experimental data

The scientific agent is evaluated across nine tasks of increasing complexity. These tasks progressively moved responsibility for interrogating and analyzing experimental data from the user to the agent, from record discovery through autonomous quantitative analysis (Table 1). All numerical calculations are performed by MCP-accessible functions on the DataFed stored arrays only. The language model only selected tools and interpreted the executed results. At Levels 1-5, the agent is evaluated for foundational capabilities required to access and interrogate experimental data. It located relevant *Pantoea* YR343 records in DataFed, retrieved and compared experimental metadata, inspected standardized HDF5/NeXus files, and generated visualizations and quantitative analyses. For BioFilm_10%_0.h5.nxs, the agent identified 18 measurement channels represented as 256×256 arrays, including topography, deflection, scanner/controller, and phase-related measurements. Representative outputs included visualization of Forward Topography and analysis of its value distribution (Figure 4a-b).

**Table 1.** Quantitative comparison of forward and backward AFM topography from the same experimental record.

| **Measurement** | **Result (m)** |
|---|---|
| Forward topography mean | (2.5438889 x10<sup>-6</sup>) |
| Backward topography mean | (2.5438090 x 10<sup>-6</sup>) |
| Mean difference | (7.98 x 10<sup>-11</sup>) |
| MAE | (1.02 x 10<sup>-8</sup>) |
| RMSE | (1.29 x 10<sup>-8</sup>) |
| Pearson (r) | 0.9984 |

**Table 2.** Progressive evaluations tested for scientific-agent capability.

| Complexity level | Capability evaluated | Representative task | Agent result |
|---|---|---|---|
| 1 | Record discovery | Find *Pantoea* YR343 datasets | Located relevant DataFed records |
| 2 | Metadata interrogation | Identify available metadata | Retrieved and interpreted record metadata |
| 3 | Cross-record comparison | Compare AFM scan size/resolution | Identified comparable acquisition properties |
| 4 | Dataset discovery/visualization | Visualize AFM topography | Identified and visualized the relevant HDF5 dataset |
| 5 | Single-dataset analysis | Analyze topography distribution | Generated distribution and descriptive statistics |
| 6 | Instructed quantitative comparison | Compare corresponding Forward/Backward Topography | Executed quantitative dataset comparison |
| 7 | Autonomous analysis selection | Select a meaningful within-record analysis | Selected and executed a comparison, but showed limitations in instruction adherence and interpretation |
| 8 | Independent-record analysis selection | Determine how independent AFM scans should be compared | Rejected pixel-wise correspondence and selected distribution comparison |
| 9 | Multi-step evidence-grounded interrogation | Inspect records, determine available measurements, select, execute appropriate analysis, and interpret what the result does and does not establish | Combined multiple DataFed and scientific-analysis calls and separated the measured result from unsupported causal interpretation |

**Figure 4:**
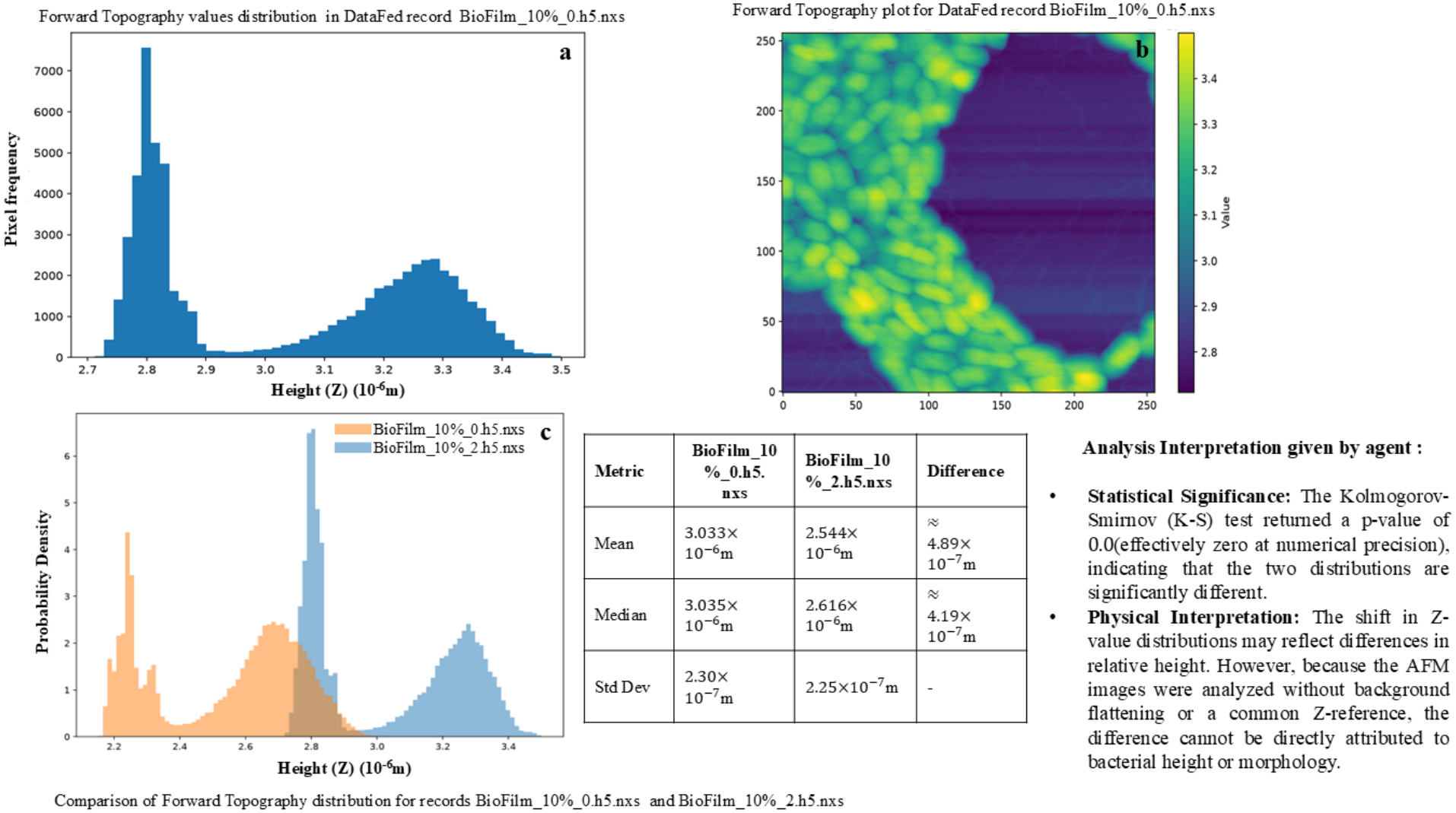
Agent-mediated quantitative analysis of AFM data. **(a)** Visualization of the Forward Topography channel from DataFed record BioFilm_10%_0.h5.nxs. **(b)** Distribution of Forward Topography values from the same AFM record. **(c)** Distribution-based comparison of Forward Topography measurements from two independent AFM records.

At Level 6, the measurement and analysis objectives are specified by the user. The agent is instructed to compare corresponding Forward and Backward Topography measurements from the same AFM record. Using inspect_h5_datasets, the agent identified the available HDF5/NeXus channels and invoked compare_datasets on the selected arrays, returning pixel-wise statistics (Table 1). This established that the agent could progress from individual-dataset interrogation to tool-grounded quantitative comparison when the measurement and analysis objective were specified.

At Layer 7, the analysis was no longer specified by the user. With reduced procedural guidance, the agent independently chose a meaningful within-record comparison (Forward vs. Backward Topography of BioFilm_10%_2.h5.nxs) and computed it (Pearson r = 0.9984, MAE = 1.02 × 10□□ m, RMSE = 1.29 × 10□□ m), recovering after an initial HDF5 inspection failure. However, it used the literature tool despite being told not to, and attributed the agreement to negligible drift or vibration, which the metrics did not establish. Layer 7 thus showed autonomous analysis selection, but weaknesses in instruction adherence and evidence-constrained interpretation.

At Level 8, the agent was given two independent AFM records (BioFilm_10%_0.h5.nxs and BioFilm_10%_2.h5.nxs) and required to determine both the comparable measurement and appropriate comparison method. It selected Forward Topography, recognized the lack of pixel-wise spatial correspondence, and appropriately chose distribution-based comparison. The agent identified a significant difference between the distributions (KS = 0.7919). It recognized that the observed shift in Z-value distributions could not be directly attributed to differences in bacterial height or morphology because the AFM images are compared directly without background flattening (Figure 4c). At Level 9, the record identities were no longer specified. The agent independently identified comparable *Pantoea* YR343 AFM records, inspected their numerical datasets, selected Forward Topography, chose and executed distribution-based comparison. Thus, the progression in levels transferred increasingly greater analytical responsibility from the user to the agent, culminating in autonomous record, measurement, and analysis-method selection.

To support scientific interpretation of experimental results, the agent was equipped with a RAG component providing access to relevant scientific literature. Evaluation using 50 benchmark questions showed that literature grounding improved response correctness and completeness while reducing unsupported claims. Independent human evaluation corroborated these improvements, and an external model-based audit showed that 97.2% of generated factual claims were supported by retrieved evidence. Detailed retrieval performance, ablation procedure, results, and grounding evaluations are provided in the Supporting Information.

### 3.4 Cross-modal reasoning toward hypothesis-driven analysis

To examine whether the agent could reason across complementary experimental modalities, we evaluated it using AFM and cryo-EM datasets of *Pantoea_YR343* available in DataFed. The agent was asked to inspect the experimental records and underlying numerical datasets, determine which measurements could meaningfully contribute to cross-modal analysis, and use scientific literature to support its interpretation. The agent sequentially invoked list_collection, inspect_record, and inspect_h5_datasets to identify and interrogate the relevant experimental data, followed by search_scientific_literature through the RAG service before generating its final synthesis. The agent identified that AFM and cryo-EM records contain fundamentally different measurement structures and cannot be directly fused as interchangeable image arrays. Specifically, AFM deflection and phase cannot be considered physically equivalent to cryo-EM image intensity, and scanner/controller channels represent instrument-specific measurements rather than shared biological descriptors. The agent recommended avoiding direct fusion of these raw measurements and proposed performing multimodal integration at the level of derived biological and geometric descriptors such as cell dimensions, area, perimeter, eccentricity, and texture-based representations (Fig. 5). These recommendations suggest a potential route toward cross-modal analysis through modality-specific segmentation and extraction of comparable morphological descriptors. Given the differences in imaging conditions and spatial resolution, population-level comparisons become more appropriate than direct pixel-wise correspondence. This experiment demonstrates that the agent can guide the transition from heterogeneous measurements to an evidence-supported cross-modal analysis strategy by combining dataset interrogation, measurement-level reasoning, and literature retrieval within a single task. The proposed features serve as candidates for future multimodal analysis rather than a validated fusion model itself. This establishes an intermediate capability, demonstrating that agentic AI can successfully identify scientifically plausible common representations from complementary data modalities. In its current form, this architecture establishes an infrastructure for connecting experimental measurements, quantitative analysis, and literature evidence within an agent-accessible workflow which can inspect, analyze and plot data from available datasets in DataFed. In the next step, we intend to advance toward prospective experimental reasoning by integrating closed-loop experiments, where newly acquired measurements validate agent hypotheses against quantitative data and literature evidence.

**Figure 5.**
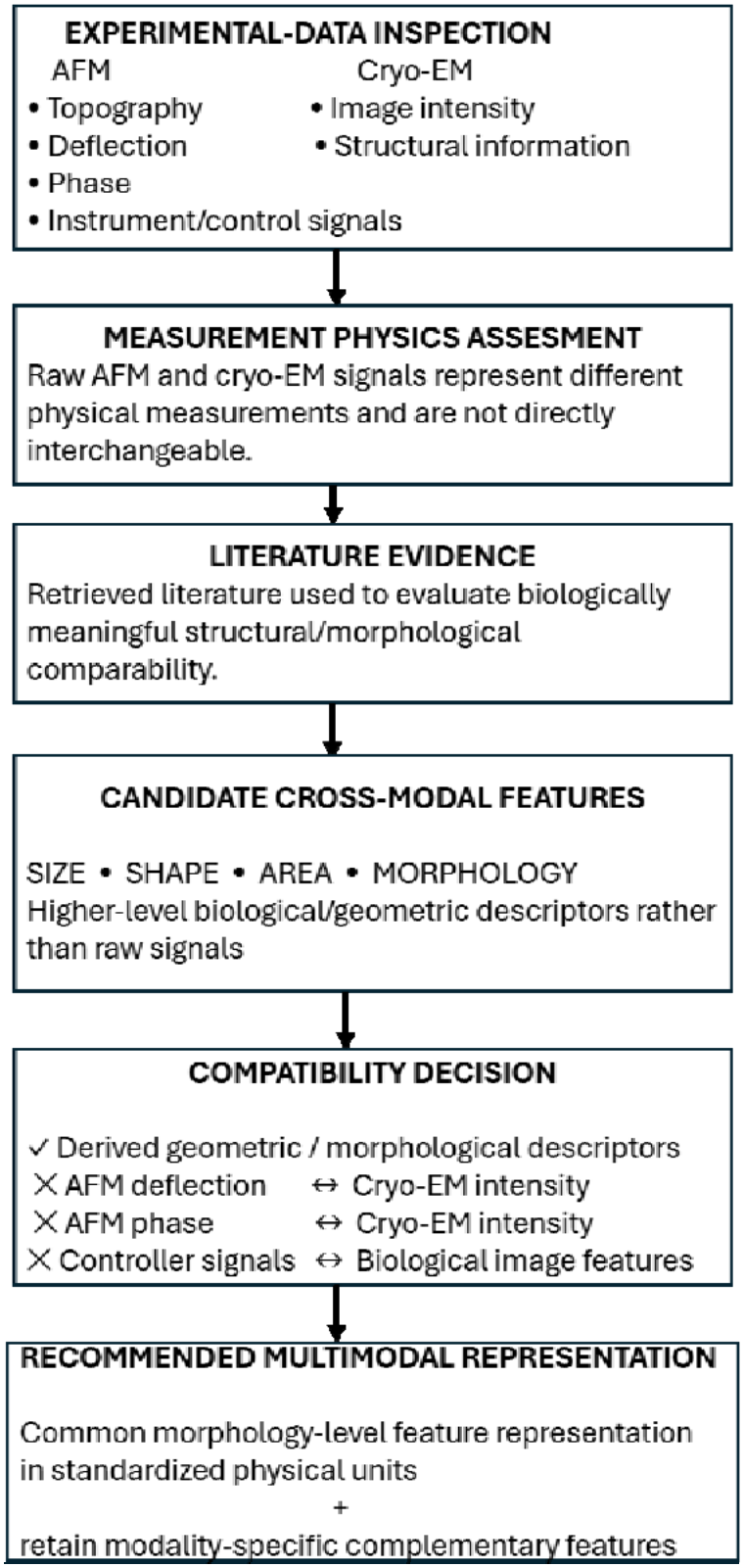
Cross-modal reasoning across heterogeneous microscopy measurements. The agent inspected AFM and cryo-EM experimental data, distinguished modality-specific measurement physics, retrieved supporting scientific literature through RAG, and proposed higher-level geometric and morphological descriptors as candidate features for cross-modal analysis. Raw measurements arising from different physical processes were excluded from direct fusion. The workflow therefore progressed from experimental-data interrogation to an evidence-supported candidate multimodal representation; multimodal fusion itself was not performed.

## 4. Limitations

A primary limitation of the current implementation is that workflow automation is more general than the downstream analysis models. Although the Airflow pipelines can continuously ingest, standardize, register, and process microscopy data, the segmentation model demonstrated here was developed specifically for the bacterial imaging dataset and is not expected to generalize to unrelated samples. Unconditional execution of the same analysis DAG on heterogeneous facility data could therefore produce inappropriate or uninterpretable results. Scaling the framework to a shared user facility will consequently require explicit routing of incoming datasets according to modality, experiment, or project, with each data class linked to an appropriate analysis workflow and validated model. In addition, heterogeneous and unrelated datasets accumulated within a common DataFed environment can complicate automated discovery and routing. Future deployment will therefore require more structured organization of modality- or project-specific data collections together with a registry of corresponding analysis models and workflows, allowing automation to select the appropriate processing pathway rather than applying a single analysis pipeline indiscriminately. A second operational limitation is the division between manual and automated workflow components. Manual tasks requiring human interaction such as registering sample, QR tracking, manual metadata upload are currently handled through GUI, whereas continuous data monitoring and downstream processing are orchestrated through Airflow. Therefore, users are still required to transition between the two interfaces depending on the stage of the experiment. Agentic execution introduces an additional limitation: successful tool invocation does not guarantee that the selected analysis or resulting scientific interpretation is appropriate. Consequently, higher-level agent-generated interpretations and hypotheses still require scientific validation.

## 5. Conclusions

We developed an integrated scientific-agent framework that connects physical sample tracking, automated experimental-data orchestration, standardized and provenance-aware DataFed records, executable MCP analysis tools, and literature-grounded LLM reasoning. The framework was demonstrated across microscopy workflows in which Airflow coordinated data ingestion and processing, while the agent interrogated experimental records, selected and executed quantitative analyses, and retrieved scientific literature when external evidence was required. The evaluations showed a progression from data access to scientific reasoning. The agent distinguished analyses appropriate for corresponding and independent measurements, integrated experimental observations with retrieved literature, and reasoned across heterogeneous AFM and cryo-EM measurements while avoiding direct comparison of physically incompatible signals. Literature grounding via RAG improved response quality and reduced unsupported claims. Finally, the agent used existing AFM data to generate a measurable hypothesis and define a prospective prediction for a subsequent bacterial AFM experiment. Together, these results demonstrate a workflow in which experimental data can move from acquisition and provenance tracking to quantitative analysis, literature-supported interpretation, and prospective hypothesis formulation within a common architecture. The remaining step toward experimental closure is to evaluate the prespecified prediction against newly acquired data and return that evidence to the workflow, completing the cycle from measurement to hypothesis and subsequent experimental test.

## Supporting information

Rag_human evaluation10_questions

## Data and Code Availability

The source code for the Autonomous Scientific Data Framework, including automated Airflow orchestration, MCP-based scientific analysis, and RAG services is available at https://github.com/Sireesiru/Autonomous-Scientific-Data-Framework. Version 1.0.0 is archived on Zenodo at https://doi.org/10.5281/zenodo.25018126. The experimental datasets supporting the findings of this study are available through Zenodo at https://doi.org/10.5281/zenodo.25018380. The same experimental datasets and their associated provenance records are maintained in DataFed (https://datafed.ornl.gov, CNMS DataFed Repo) federal database also.

## Acknowledgments

The authors gratefully acknowledge Brian Ofsthus for his assistance with cryoEM database management and seamless data transfer from the microscope facility to the data center. This work is supported by the U.S. Department of Energy, Office of Science FWP ERKCZ64, Structure Guided Design of Materials to Optimize the Abiotic-Biotic Material Interface, as part of the Biopreparedness Research Virtual Environment (BRaVE) initiative. A portion of L.M.’s effort was supported by the Center for Nanophase Materials Sciences (CNMS), which is a U.S. Department of Energy, Office of Science User Facility at Oak Ridge National Laboratory. Microscopy was performed using instrumentation within ORNL’s Materials Characterization Core provided by UT-Battelle, LLC, under Contract No. DE-AC05-00OR22725 with the DOE and sponsored by the Laboratory Directed Research and Development Program of Oak Ridge National Laboratory, managed by UT-Battelle, LLC, for the U.S. Department of Energy. The United States Government retains and the publisher, by accepting the article for publication, acknowledges that the United States Government retains a non-exclusive, paid-up, irrevocable, world-wide license to publish or reproduce the published form of this manuscript, or allow others to do so, for the United States Government purposes. The Department of Energy will provide public access to these results of federally sponsored research in accordance with the DOE Public Access Plan(*http://energy.gov/downloads/doe-public-access-plan*).

## Author contributions

S. S. M. conceptualized the study design, developed the methodology, built ML pipelines, result analysis, code repository and manuscript writing. S. R. B., L. X.Z., A. N. B., J. L. M.-F. contributed to growing the bacterial cultures and bioimaging. R. M. S., M. C., L. C. carried out experimental AFM imaging while L. N. M, C. R. H and A. N. W. acquired the Cryo-EM images. H.A., S.B.H grew the BTO sample in PLD experiment, E. H., and J. L contributed in developing the sample tracking graphical user interface, R. K. V. supervised the overall study. The original draft is written by S. S. M. while all authors reviewed and edited the manuscript. Funding is acquired by S. R.

## References

(1) Wilkinson, M. D.; Sansone, S.-A.; Méndez, E.; David, R.; Dennis, R.; Hecker, D.; Kleemola, M.; Lacagnina, C.; Nikiforova, A.; Castro, L. J. Community-Driven Governance of FAIRness Assessment: An Open Issue, an Open Discussion. Open Res Europe 2023, 2, 146. 10.12688/openreseurope.15364.2

(2) Hammer, M.; Huisman, M.; Rigano, A.; Boehm, U.; Chambers, J. J.; Gaudreault, N.; North, A. J.; Pimentel, J. A.; Sudar, D.; Bajcsy, P.; et al. Towards Community-Driven Metadata Standards for Light Microscopy: Tiered Specifications Extending the OME Model. Nat Methods 2021, 18 (12), 1427–1440. 10.1038/s41592-021-01327-9

(3) Taillon, J. A.; Barnard, E. S.; Bartolo, L. M.; Chan, M. K. Y.; Stach, E. A.; Taheri, M. L.; Brinson, L. C.; Voorhees, P. W. MaRDA FAIR Materials Microscopy and LIMS Data Working Groups’ Community Recommendations. MRS Bulletin 2025, 50 (7), 793–804. 10.1557/s43577-025-00882-2

(4) Poger, D.; Yen, L.; Braet, F. Big Data in Contemporary Electron Microscopy: Challenges and Opportunities in Data Transfer, Compute and Management. Histochem Cell Biol 2023, 160 (3), 169–192. 10.1007/s00418-023-02191-8

(5) Walters, W. H.; Wilder, E. I. Fabrication and Errors in the Bibliographic Citations Generated by ChatGPT. Sci Rep 2023, 13 (1), 14045. 10.1038/s41598-023-41032-5

(6) Kalai, A. T.; Nachum, O.; Vempala, S. S.; Zhang, E. Evaluating Large Language Models for Accuracy Incentivizes Hallucinations. Nature 2026, 653 (8116), 1047–1051. 10.1038/s41586-026-10549-w

(7) Lewis, P.; Perez, E.; Piktus, A.; Petroni, F.; Karpukhin, V.; Goyal, N.; Küttler, H.; Lewis, M.; Yih, W.; Rocktäschel, T.; et al. Retrieval-Augmented Generation for Knowledge-Intensive NLP Tasks. arXiv April 12, 2021. 10.48550/arXiv.2005.11401

(8) Ding, K.; Yu, J.; Huang, J.; Yang, Y.; Zhang, Q.; Chen, H. SciToolAgent: A Knowledge-Graph-Driven Scientific Agent for Multitool Integration. Nat Comput Sci 2025, 5 (10), 962–972. 10.1038/s43588-025-00849-y

(9) Yue, L.; Ko, C.-Y.; Chen, P.-Y.; Di, S.; Pan, S. Building MCP-Native Hierarchical AI Scientist Ecosystems: A Perspective on Scaling Multi-Agent Scientific Discovery. Front. Artif. Intell. 2026, 9, 1820375. 10.3389/frai.2026.1820375

(10) Apache Software Foundation. Apache Airflow Documentation, Version 2.10.5. https://airflow.apache.org/docs/apache-airflow/2.10.5/

(11) Stansberry, D.; Somnath, S.; Breet, J.; Shutt, G.; Shankar, M. DataFed: Towards Reproducible Research via Federated Data Management. arXiv 2020. 10.48550/ARXIV.2004.03710

(12) Introducing the Model Context Protocol. https://www.anthropic.com/news/model-context-protocol (accessed 2026-11-30)

(13) Ruscone, M.; Vazquez, M.; Valencia, A. Intelligent Tool Orchestration for Rapid Mechanistic Model Prototyping: MCP Servers as AI-Biology Interfaces. npj Syst Biol Appl 2026, 12 (1), 145. 10.1038/s41540-026-00767-3

(14) Madugula, S. S.; Brown, S. R.; Bible, A. N.; Millan-Solsona, R.; Checa, M.; Massenburg, L.; Williams, A. N.; Collins, L.; Harris, S. B.; Morrell-Falvey, J. L.; et al. Facility-Scale Workflows for Data Acquisition, Standardization, Machine Learning Analysis, and Reproducible Science. Digital Discovery 2026, 5 (9), 3814–3824. 10.1039/D6DD00263C

(15) Vasudevan, R. K.; Valleti, S. M.; Ziatdinov, M.; Duscher, G.; Somnath, S. A Processing and Analytics System for Microscopy Data Workflows: The Pycroscopy Ecosystem of Packages. Adv. Theory Simul. 2023, 6 (11), 2300247. 10.1002/adts.202300247.

(16) sidpy.sid.dataset.Dataset - sidpy 0.12.8 documentation. https://pycroscopy.github.io/sidpy/_autosummary/sidpy.sid.dataset.Dataset.html (accessed 2026-01-06)

(17) Somnath, S.; Smith, C. R.; Laanait, N.; Vasudevan, R. K.; Ievlev, A.; Belianinov, A.; Lupini, A. R.; Shankar, M.; Kalinin, S. V.; Jesse, S. USID and Pycroscopy --Open Frameworks for Storing and Analyzing Spectroscopic and Imaging Data. arXiv 2019. 10.48550/ARXIV.1903.09515

(18) Könnecke, M.; Akeroyd, F. A.; Bernstein, H. J.; Brewster, A. S.; Campbell, S. I.; Clausen, B.; Cottrell, S.; Hoffmann, J. U.; Jemian, P. R.; Männicke, D.; et al. The NeXus Data Format. J. Appl. Crystallogr. 2015, 48, 301–305. 10.1107/S1600576714027575.

(19) Millan-Solsona, R.; Brown, S. R.; Zhang, L.; Madugula, S. S.; Zhao, H.; Dumerer, B.; Bible, A. N.; Lavrik, N. V.; Vasudevan, R. K.; Biswas, A.; et al. Analysis of Biofilm Assembly by Large Area Automated AFM. npj Biofilms Microbiomes 2025, 11 (1), 75. 10.1038/s41522-025-00704-y

(20) Allen, B.; Bresnahan, J.; Childers, L.; Foster, I.; Kandaswamy, G.; Kettimuthu, R.; Kordas, J.; Link, M.; Martin, S.; Pickett, K.; et al. Software as a Service for Data Scientists. Commun. ACM 2012, 55 (2), 81–88. 10.1145/2076450.2076468

(21) Gemma Team; Mesnard, T.; Hardin, C.; Dadashi, R.; Bhupatiraju, S.; Pathak, S.; Sifre, L.; Rivière, M.; Kale, M. S.; Love, J.; et al. Gemma: Open Models Based on Gemini Research and Technology. arXiv 2024. 10.48550/ARXIV.2403.08295

(22) FastMCP: The framework for MCP. FastMCP. https://gofastmcp.com (accessed 2026-11-09)

(23) Collette, A.; Kluyver, T.; Caswell, T. A.; Tocknell, J.; Kieffer, J.; Jelenak, A.; Scopatz, A.; Dale, D.; Chen; VINCENT, T.; et al. H5py/H5py: 3.7.0, 2022. 10.5281/ZENODO.6575970

(24) Harris, C. R.; Millman, K. J.; Van Der Walt, S. J.; Gommers, R.; Virtanen, P.; Cournapeau, D.; Wieser, E.; Taylor, J.; Berg, S.; Smith, N. J.; Kern, R.; Picus, M.; Hoyer, S.; Van Kerkwijk, M. H.; Brett, M.; Haldane, A.; Del Río, J. F.; Wiebe, M.; Peterson, P.; Gérard-Marchant, P.; Sheppard, K.; Reddy, T.; Weckesser, W.; Abbasi, H.; Gohlke, C.; Oliphant, T. E. Array Programming with NumPy. Nature 2020, 585 (7825), 357–362. 10.1038/s41586-020-2649-2

(25) Virtanen, P.; Gommers, R.; Oliphant, T. E.; Haberland, M.; Reddy, T.; Cournapeau, D.; Burovski, E.; Peterson, P.; Weckesser, W.; Bright, J.; et al. SciPy 1.0: Fundamental Algorithms for Scientific Computing in Python. Nat Methods 2020, 17 (3), 261–272. 10.1038/s41592-019-0686-2

(26) Hunter, J. D. Matplotlib: A 2D Graphics Environment. Comput. Sci. Eng. 2007, 9 (3), 90–95. 10.1109/MCSE.2007.55

(27) Wang, L.; Yang, N.; Huang, X.; Yang, L.; Majumder, R.; Wei, F. Improving Text Embeddings with Large Language Models. arXiv 2024. 10.48550/ARXIV.2401.00368

(28) Johnson, J.; Douze, M.; Jegou, H. Billion-Scale Similarity Search with GPUs. IEEE Trans. Big Data 2021, 7 (3), 535–547. 10.1109/TBDATA.2019.2921572

(29) Carbonell, J.; Goldstein, J. The Use of MMR, Diversity-Based Reranking for Reordering Documents and Producing Summaries. In Proceedings of the 21st annual international ACM SIGIR conference on Research and development in information retrieval; ACM: Melbourne Australia, 1998; pp 335–336. 10.1145/290941.291025

(30) PyMuPDF documentation. https://pymupdf.readthedocs.io/en/latest/ (accessed 2026-11-09)

(31) FastAPI - FastAPI. https://fastapi.tiangolo.com/?utm_source=chatgpt.com (accessed 2026-11-09)

(32) GPT-5.6: Frontier intelligence that scales with your ambition. OpenAI. https://openai.com/index/gpt-5-6/ (accessed 2026-11-09)

